# Specificity-subunit truncation drives repeated loss of Type I restriction in multi-host *Streptococcus agalactiae*

**DOI:** 10.64898/2026.11.30.770246

**Authors:** Hussein Aliu Sule, Choo Yee Yu, Syafinaz Amin-Nordin, Md Yasin Ina Salwany, Mohammad Noor Azmai Amal

**Affiliations:** Laboratory of Aquatic Animal Health and Therapeutics, Institute of Bioscience, Universiti Putra Malaysia, 43400 UPM Serdang, Selangor, Malaysia; Laboratory of Vaccine and Biomolecules, Institute of Bioscience, Universiti Putra Malaysia, 43400 UPM Serdang, Selangor, Malaysia; Department of Medical Microbiology, Faculty of Medicine and Health Sciences, Universiti Putra Malaysia, 43400 UPM Serdang, Selangor, Malaysia; Department of Medical Microbiology, Hospital Sultan Abdul Aziz Shah, Universiti Putra Malaysia, 43400 UPM Serdang, Selangor, Malaysia; Department of Aquaculture, Faculty of Agriculture, Universiti Putra Malaysia, 43400 UPM Serdang, Selangor, Malaysia; Department of Biology, Faculty of Science, Universiti Putra Malaysia, 43400 UPM Serdang, Selangor, Malaysia

## Abstract

Type I restriction-modification systems determine which foreign DNA a bacterial lineage will accept, and the functional state of this system across *Streptococcus agalactiae* has not been described. Five *S. agalactiae* isolates from farmed tilapia, human clinical infection and water buffalo were sequenced using Oxford Nanopore R10.4.1 chemistry, closed to single chromosomes, and characterised for base-resolution methylation, restriction-modification content and mobile-element composition. Methylation was adenine-dominated, two genomes carrying abundant 6-methyladenine and three almost none. The difference lay not in the Type I methyltransferase, intact at 487 to 526 amino acids in all five genomes, nor in the presence of an *hsdS* gene, but in the integrity of the specificity subunit. The three non-methylating genomes retained a 64 amino acid stub at the operon position and a distant 196 amino acid copy that structural modelling aligned to one target-recognition domain of the full-length subunit. Across 1,742 host-labelled public genomes the components were unevenly and not independently distributed, an *hsdS* gene occurring in 99.3%, the methyltransferase in 72.2%, the restriction subunit in 36.2% and a full-length specificity subunit in 20.9%. The most frequent state, in 45.5% of genomes, was a methyltransferase with no restriction subunit, a distribution consistent with progressive loss and not with horizontal acquisition of an intact operon. Loss was fixed within lineages and occurred in at least 51 sequence types across all three host classes. Genomes with the least functional system were predominantly fish-associated, and these lineages carried tetracycline and macrolide resistance on Tn916 and Tn5253 elements.

**IMPORTANCE:** *Streptococcus agalactiae* causes invasive disease in newborn infants, mastitis in cattle and buffalo, and mortality in farmed tilapia, and the same bacterial lineages are found in more than one of these hosts. Bacteria limit the uptake of foreign DNA using restriction-modification systems, which destroy incoming DNA that does not carry the correct chemical mark. This study shows that most lineages of this species can no longer perform that function, because the subunit directing the system to its target sequence has been truncated, even though the enzyme that applies the mark remains intact. The lineages with the least functional system are predominantly those associated with farmed fish, and these also carry tetracycline and macrolide resistance genes on mobile elements. Because the gene directing this system is usually still present, counting these genes records a barrier that no longer functions, so its integrity needs direct assessment.

## INTRODUCTION

Methylation of the bacterial chromosome regulates transcription and phenotype as well as defence (1). Type I restriction-modification systems methylate a defined chromosomal sequence and cleave the same sequence when it is encountered in an unmethylated state, and they act as an early determinant of which incoming DNA a bacterial lineage will accept (2, 3). The system comprises three genes. HsdM applies the methyl mark, HsdR cleaves unmethylated DNA, and HsdS directs both activities by recognising a bipartite target sequence through two target-recognition domains (4, 5). Loss of any component alters the range of DNA a lineage can acquire, and the order of loss is constrained, since an unmethylated chromosome is a substrate for its own restriction endonuclease (6).

This barrier operates across several host boundaries in *Streptococcus agalactiae*. The species causes neonatal sepsis and meningitis, invasive disease in non-pregnant adults, contagious mastitis in cattle and buffalo, and mass mortality in farmed tilapia (7–10), and individual lineages are recovered from more than one of these hosts, with host spectrum determined largely by accessory gene content (11). Sequence type 283, adapted to freshwater fish, was responsible for the first documented foodborne outbreak of invasive group B streptococcal disease in adults and has since become a substantial cause of invasive human infection in Southeast Asia (12, 13). Where host reservoirs are connected in this way, the determinants of gene flow between lineages are of epidemiological relevance.

The streptococci differ in how much of the Type I system they retain, and several species have been characterised in detail. *S. pneumoniae* carries the complete operon together with at least one *hsdS* pseudogene at every locus examined, and recombines these cassettes to alter recognition specificity and colony phenotype (4, 14, 15). *S. suis* shows comparable behaviour through SsuCC20p, which determines its methylome and influences virulence (5). Group A *Streptococcus* retains the operon in almost all of 224 genomes but has lost the spare specificity alleles, and therefore methylates at a fixed specificity without switching (16). A Type II system acquired by the CC17 clade acts as a barrier to genetic exchange, accounts for the low recombination rate of that clade, and regulates gene expression (2), and base-resolution methylomes have been described for four human clinical strains (17).

The status of the Type I system across *S. agalactiae* as a whole remains unresolved. The four published methylomes (17) derive from human clinical strains and do not describe the fish and ruminant lineages that make this organism a multi-host pathogen, and an analysis of acquisition within one clade does not establish the state of the system in the remainder of the species. That gap has been noted for the beta-haemolytic streptococci generally and addressed for group A (16). The equivalent question for group B has not been examined, and it is not known whether this species resembles *S. pneumoniae*, in retaining both operon and cassettes, or group A, in retaining the operon alone.

The present study reports the first methylomes of *S. agalactiae* from fish and ruminant hosts, together with two human genomes, in order to establish the position of this species within that comparison. Five isolates were closed to single chromosomes, their methylation called at base resolution, their restriction-modification repertoire annotated and modelled structurally, and their mobile elements reconstructed. The mechanism identified in these genomes was then tested against 1,742 host-labelled public genomes, and the resulting distribution examined in relation to the mobile resistance determinants carried by the same lineages.

## RESULTS

### Assembly and methylation profiles

The five chromosomes were closed at 2.04 to 2.27 Mb and 35.4 to 35.8% G+C, at a read depth of 142 to 667-fold (Table 1).

**TABLE 1.**
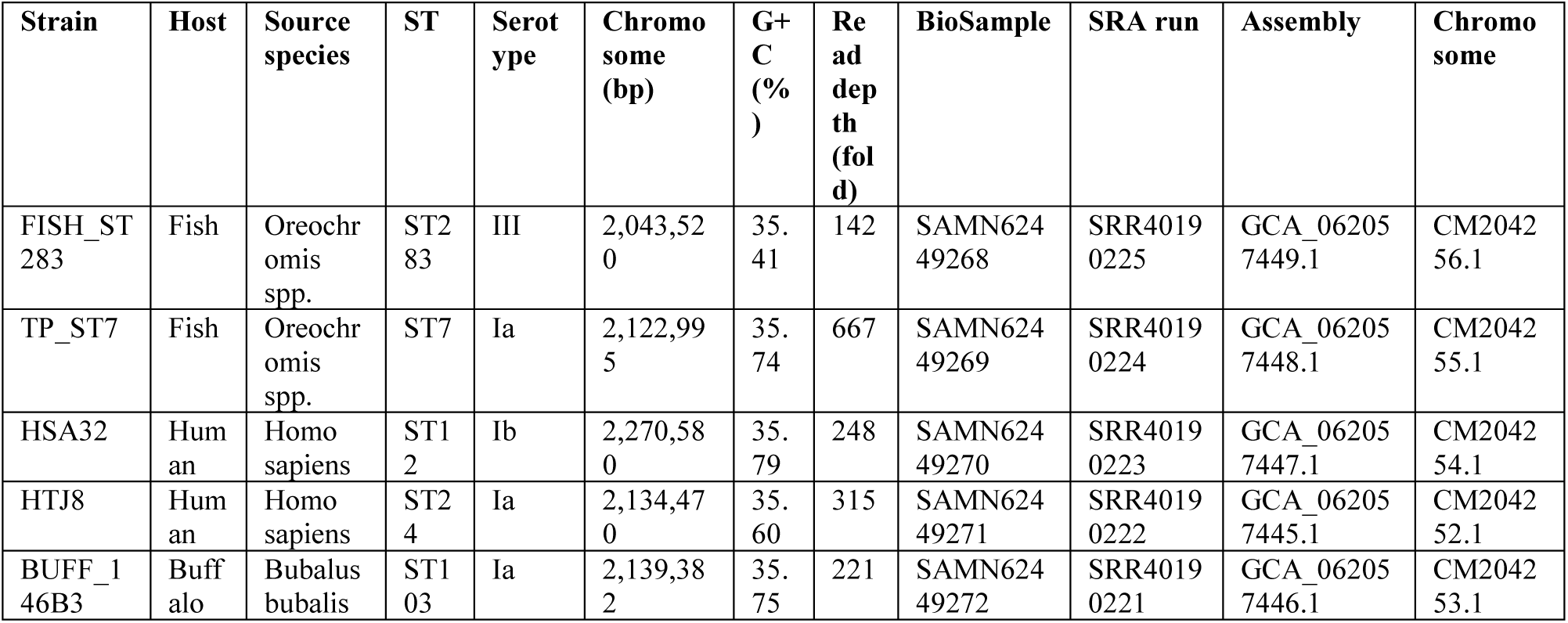
Isolate panel and assembly statistics. Strain designation, host of origin, source species, sequence type, capsular serotype, chromosome length, G+C content, read depth and the BioSample, sequence-read, assembly and chromosome accessions for each of the five genomes. Read depth is the total bases in the deposited sequencing run divided by the chromosome length.

| **Strain** | **Host** | **Source species** | **ST** | **Serotype** | **Chromosome (bp)** | **G+C (%)** | **Read depth (fold)** | **BioSample** | **SRA run** | **Assembly** | **Chromosome** |
|---|---|---|---|---|---|---|---|---|---|---|---|
| FISH_ST283 | Fish | Oreochromis spp. | ST283 | III | 2,043,520 | 35.41 | 142 | SAMN62449268 | SRR40190225 | GCA_062057449.1 | CM204256.1 |
| TP_ST7 | Fish | Oreochromis spp. | ST7 | Ia | 2,122,995 | 35.74 | 667 | SAMN62449269 | SRR40190224 | GCA_062057448.1 | CM204255.1 |
| HSA32 | Human | Homo sapiens | ST12 | Ib | 2,270,580 | 35.79 | 248 | SAMN62449270 | SRR40190223 | GCA_062057447.1 | CM204254.1 |
| HTJ8 | Human | Homo sapiens | ST24 | Ia | 2,134,470 | 35.60 | 315 | SAMN62449271 | SRR40190222 | GCA_062057445.1 | CM204252.1 |
| BUFF_146B3 | Buffalo | Bubalus bubalis | ST103 | Ia | 2,139,382 | 35.75 | 221 | SAMN62449272 | SRR40190221 | GCA_062057446.1 | CM204253.1 |

**TABLE 2.** Type I restriction-modification components per closed genome and the population state distribution. For each closed genome, the length in amino acids of HsdM and HsdR, the lengths of the HsdS copies in the operon and elsewhere on the chromosome, whether a cassette invertase is present, the locus span, the assigned state and whether functional Type I methylation was detected. For the 1,742-genome population, the count and frequency of each of the five mutually exclusive states overall and within each host class.

| *Closed genomes* |  |  |  |  |  |  |  |  |  |
| **ST** | **HsdM (aa)** | **HsdR (aa)** | **HsdS in the operon (aa)** | **HsdS elsewhere (aa)** | **Full-length HsdS (>=330 aa)** | **Cassette invertase** | **Locus span (kb)** | **Assigned state** | **Type I methylation detected** |
|---|---|---|---|---|---|---|---|---|---|
| ST283 | 526 | absent | 64 | 196 | no | absent | 1637.9–1639.7 | M only | no |
| ST7 | 526 | absent | 64 | 196 | no | absent | 1740.6–1742.4 | M only | no |
| ST12 | 526 | absent | 64 | 196 | no | absent | 1824.0–1825.8 | M only | no |
| ST24 | 487 | 774 | 523 + 189 + 429 | 196 | yes | PsrA | 237.0–245.0 | complete, multi-cassette | yes |
| ST103 | 526 | 991 | 399 | 196 | yes | absent | 1810.6–1816.3 | complete, single specificity | yes |
| *Population of 1,742 genomes* |  |  |  |  |  |  |  |  |  |
| **State** | **All genomes (n)** | **All genomes (%)** | **Fish (n=573)** | **Human (n=600)** | **Livestock (n=569)** |  |  |  |  |
| HsdM only | 792 | 45.5 | 412 (71.9%) | 214 (35.7%) | 166 (29.2%) |  |  |  |  |
| Complete (HsdM + HsdR + full-length HsdS) | 363 | 20.8 | 37 (6.5%) | 125 (20.8%) | 201 (35.3%) |  |  |  |  |
| Neither HsdM nor HsdR | 320 | 18.4 | 79 (13.8%) | 190 (31.7%) | 51 (9.0%) |  |  |  |  |
| HsdR without HsdM | 164 | 9.4 | 0 (0.0%) | 37 (6.2%) | 127 (22.3%) |  |  |  |  |
| HsdM + HsdR, truncated HsdS only | 103 | 5.9 | 45 (7.9%) | 34 (5.7%) | 24 (4.2%) |  |  |  |  |
| Total | 1742 | 100.0 | 573 (100.0%) | 600 (100.0%) | 569 (100.0%) |  |  |  |  |

**TABLE 3.** Mobile-element inventory with determinant carriage. For each of the 125 element calls across the five genomes, the element class, length, chromosomal coordinates, the acquired resistance determinants it carries, and whether it is redundant with a call of another class. Setting aside the 14 redundant genomic islands leaves 111 discrete elements.

| **ST** | **Host** | **Chromosome** | **Element class** | **Element ID** | **Start** | **End** | **Length (bp)** | **Resistance determinants** | **Redundant with** |
|---|---|---|---|---|---|---|---|---|---|
| ST283 | fish | CM204256.1 | Insertion sequence | ST283_IS_10 | 31 | 1,274 | 1,243 | - | - |
| ST283 | fish | CM204256.1 | Insertion sequence | ST283_IS_11 | 122,481 | 124,052 | 1,571 | - | - |
| ST283 | fish | CM204256.1 | Genomic island | ST283_genomic_island_0 | 139,000 | 147,829 | 8,829 | - | ST283_IS_12 |
| ST283 | fish | CM204256.1 | Insertion sequence | ST283_IS_12 | 143,528 | 145,238 | 1,710 | - | - |
| ST283 | fish | CM204256.1 | Insertion sequence | ST283_IS_13 | 147,422 | 148,285 | 863 | - | - |
| ST283 | fish | CM204256.1 | Insertion sequence | ST283_IS_14 | 464,336 | 465,195 | 859 | - | - |
| ST283 | fish | CM204256.1 | Genomic island | ST283_genomic_island_1 | 581,245 | 596,756 | 15,511 | - | ST283_IS_15 |
| ST283 | fish | CM204256.1 | Insertion sequence | ST283_IS_15 | 595,712 | 596,417 | 705 | - | - |
| ST283 | fish | CM204256.1 | Insertion sequence | ST283_IS_16 | 615,649 | 616,833 | 1,184 | - | - |
| ST283 | fish | CM204256.1 | Insertion sequence | ST283_IS_17 | 937,347 | 938,206 | 859 | - | - |
| ST283 | fish | CM204256.1 | Insertion sequence | ST283_IS_18 | 1,090,800 | 1,091,659 | 859 | - | - |
| ST283 | fish | CM204256.1 | Insertion sequence | ST283_IS_19 | 1,122,804 | 1,123,663 | 859 | - | - |
| ST283 | fish | CM204256.1 | Insertion sequence | ST283_IS_20 | 1,199,053 | 1,200,479 | 1,426 | - | - |
| ST283 | fish | CM204256.1 | ICE / IME | ST283_ICE/IME_106 | 1,663,521 | 1,665,437 | 1,916 | tet(M) | - |
| ST283 | fish | CM204256.1 | Insertion sequence | ST283_IS_21 | 1,898,691 | 1,899,556 | 865 | - | - |
| ST283 | fish | CM204256.1 | Insertion sequence | ST283_IS_22 | 1,967,619 | 1,968,478 | 859 | - | - |
| ST283 | fish | CM204256.1 | Genomic island | ST283_genomic_island_2 | 1,987,380 | 2,001,744 | 14,364 | - | ST283_prophage_0 |
| ST283 | fish | CM204256.1 | Prophage | ST283_prophage_0 | 1,988,463 | 2,000,239 | 11,776 | - | - |
| ST7 | fish | CM204255.1 | Insertion sequence | ST7_IS_23 | 31 | 1,274 | 1,243 | - | - |
| ST7 | fish | CM204255.1 | Insertion sequence | ST7_IS_24 | 124,328 | 125,861 | 1,533 | - | - |
| ST7 | fish | CM204255.1 | Genomic island | ST7_genomic_island_3 | 140,828 | 152,990 | 12,162 | - | ST7_IS_25 |
| ST7 | fish | CM204255.1 | Insertion sequence | ST7_IS_25 | 145,356 | 147,067 | 1,711 | - | - |
| ST7 | fish | CM204255.1 | Insertion sequence | ST7_IS_26 | 153,827 | 154,690 | 863 | - | - |
| ST7 | fish | CM204255.1 | Insertion sequence | ST7_IS_27 | 266,545 | 268,084 | 1,539 | - | - |
| ST7 | fish | CM204255.1 | Insertion sequence | ST7_IS_28 | 280,356 | 281,582 | 1,226 | - | - |
| ST7 | fish | CM204255.1 | Insertion sequence | ST7_IS_29 | 318,455 | 319,998 | 1,543 | - | - |
| ST7 | fish | CM204255.1 | Insertion sequence | ST7_IS_30 | 414,029 | 414,986 | 957 | - | - |
| ST7 | fish | CM204255.1 | Insertion sequence | ST7_IS_31 | 454,924 | 456,355 | 1,431 | - | - |
| ST7 | fish | CM204255.1 | Insertion sequence | ST7_IS_32 | 509,469 | 511,008 | 1,539 | - | - |
| ST7 | fish | CM204255.1 | Insertion sequence | ST7_IS_33 | 570,943 | 572,482 | 1,539 | - | - |
| ST7 | fish | CM204255.1 | Insertion sequence | ST7_IS_34 | 602,275 | 603,501 | 1,226 | - | - |
| ST7 | fish | CM204255.1 | Genomic island | ST7_genomic_island_4 | 602,682 | 608,934 | 6,252 | - | ST7_IS_34, ST7_IS_35 |
| ST7 | fish | CM204255.1 | Insertion sequence | ST7_IS_35 | 606,051 | 606,756 | 705 | - | - |
| ST7 | fish | CM204255.1 | Prophage | ST7_prophage_1 | 619,844 | 675,317 | 55,473 | - | - |
| ST7 | fish | CM204255.1 | Insertion sequence | ST7_IS_36 | 675,423 | 676,607 | 1,184 | - | - |
| ST7 | fish | CM204255.1 | Insertion sequence | ST7_IS_37 | 746,533 | 748,076 | 1,543 | - | - |
| ST7 | fish | CM204255.1 | Insertion sequence | ST7_IS_38 | 784,593 | 786,138 | 1,545 | - | - |
| ST7 | fish | CM204255.1 | Insertion sequence | ST7_IS_39 | 843,042 | 844,473 | 1,431 | - | - |
| ST7 | fish | CM204255.1 | Insertion sequence | ST7_IS_40 | 900,044 | 901,143 | 1,099 | - | - |
| ST7 | fish | CM204255.1 | Insertion sequence | ST7_IS_41 | 913,106 | 914,205 | 1,099 | - | - |
| ST7 | fish | CM204255.1 | Insertion sequence | ST7_IS_42 | 1,008,965 | 1,009,824 | 859 | - | - |
| ST7 | fish | CM204255.1 | Insertion sequence | ST7_IS_43 | 1,160,655 | 1,161,514 | 859 | - | - |
| ST7 | fish | CM204255.1 | Insertion sequence | ST7_IS_44 | 1,265,947 | 1,267,173 | 1,226 | - | - |
| ST7 | fish | CM204255.1 | Insertion sequence | ST7_IS_45 | 1,269,404 | 1,270,830 | 1,426 | - | - |
| ST7 | fish | CM204255.1 | Insertion sequence | ST7_IS_46 | 1,271,114 | 1,272,213 | 1,099 | - | - |
| ST7 | fish | CM204255.1 | Genomic island | ST7_genomic_island_5 | 1,271,153 | 1,285,798 | 14,645 | - | ST7_IS_46 |
| ST7 | fish | CM204255.1 | Insertion sequence | ST7_IS_47 | 1,345,708 | 1,346,807 | 1,099 | - | - |
| ST7 | fish | CM204255.1 | Genomic island | ST7_genomic_island_6 | 1,437,820 | 1,482,178 | 44,358 | - | ST7_IS_48, ST7_IS_49, ST7_IS_50 |
| ST7 | fish | CM204255.1 | Insertion sequence | ST7_IS_48 | 1,439,079 | 1,440,042 | 963 | - | - |
| ST7 | fish | CM204255.1 | Insertion sequence | ST7_IS_49 | 1,454,311 | 1,455,410 | 1,099 | - | - |
| ST7 | fish | CM204255.1 | Insertion sequence | ST7_IS_50 | 1,460,777 | 1,462,003 | 1,226 | - | - |
| ST7 | fish | CM204255.1 | Insertion sequence | ST7_IS_51 | 1,527,106 | 1,528,639 | 1,533 | - | - |
| ST7 | fish | CM204255.1 | Insertion sequence | ST7_IS_52 | 1,532,916 | 1,534,349 | 1,433 | - | - |
| ST7 | fish | CM204255.1 | Insertion sequence | ST7_IS_53 | 1,551,406 | 1,552,265 | 859 | - | - |
| ST7 | fish | CM204255.1 | Insertion sequence | ST7_IS_54 | 1,577,143 | 1,578,676 | 1,533 | - | - |
| ST7 | fish | CM204255.1 | Insertion sequence | ST7_IS_55 | 1,715,125 | 1,716,668 | 1,543 | - | - |
| ST7 | fish | CM204255.1 | Insertion sequence | ST7_IS_56 | 1,869,151 | 1,870,694 | 1,543 | - | - |
| ST7 | fish | CM204255.1 | Insertion sequence | ST7_IS_57 | 1,949,722 | 1,950,581 | 859 | - | - |
| ST7 | fish | CM204255.1 | Insertion sequence | ST7_IS_58 | 1,953,705 | 1,954,564 | 859 | - | - |
| ST7 | fish | CM204255.1 | Prophage | ST7_prophage_2 | 2,068,013 | 2,078,230 | 10,217 | - | - |
| ST12 | human | CM204254.1 | Insertion sequence | ST12_IS_76 | 31 | 1,274 | 1,243 | - | - |
| ST12 | human | CM204254.1 | Insertion sequence | ST12_IS_77 | 122,499 | 124,032 | 1,533 | - | - |
| ST12 | human | CM204254.1 | Genomic island | ST12_genomic_island_13 | 138,999 | 151,034 | 12,035 | - | ST12_IS_78 |
| ST12 | human | CM204254.1 | Insertion sequence | ST12_IS_78 | 143,527 | 145,237 | 1,710 | - | - |
| ST12 | human | CM204254.1 | Insertion sequence | ST12_IS_79 | 151,870 | 152,733 | 863 | - | - |
| ST12 | human | CM204254.1 | Insertion sequence | ST12_IS_80 | 245,814 | 246,622 | 808 | - | - |
| ST12 | human | CM204254.1 | ICE / IME | ST12_ICE/IME_103 | 250,163 | 262,379 | 12,216 | ant(6)-Ia, aph(3')-IIIa, cat(pC194), erm(B) | - |
| ST12 | human | CM204254.1 | Insertion sequence | ST12_IS_81 | 257,184 | 257,992 | 808 | - | - |
| ST12 | human | CM204254.1 | Insertion sequence | ST12_IS_82 | 298,413 | 299,660 | 1,247 | - | - |
| ST12 | human | CM204254.1 | Genomic island | ST12_genomic_island_14 | 627,110 | 639,970 | 12,860 | - | ST12_IS_83 |
| ST12 | human | CM204254.1 | Insertion sequence | ST12_IS_83 | 638,926 | 639,631 | 705 | - | - |
| ST12 | human | CM204254.1 | ICE / IME | ST12_ICE/IME_104 | 690,021 | 706,202 | 16,181 | aadE, ant(6)-Ia, aph(3')-IIIa, erm(B), tet(O) | - |
| ST12 | human | CM204254.1 | Insertion sequence | ST12_IS_84 | 733,221 | 734,405 | 1,184 | - | - |
| ST12 | human | CM204254.1 | Insertion sequence | ST12_IS_85 | 741,779 | 742,638 | 859 | - | - |
| ST12 | human | CM204254.1 | Prophage | ST12_prophage_7 | 820,316 | 886,292 | 65,976 | - | - |
| ST12 | human | CM204254.1 | Genomic island | ST12_genomic_island_15 | 825,972 | 871,658 | 45,686 | - | ST12_IS_86, ST12_IS_87, ST12_prophage_7 |
| ST12 | human | CM204254.1 | Insertion sequence | ST12_IS_86 | 841,146 | 842,762 | 1,616 | - | - |
| ST12 | human | CM204254.1 | Insertion sequence | ST12_IS_87 | 842,573 | 843,677 | 1,104 | - | - |
| ST12 | human | CM204254.1 | Insertion sequence | ST12_IS_88 | 1,116,407 | 1,117,266 | 859 | - | - |
| ST12 | human | CM204254.1 | Insertion sequence | ST12_IS_89 | 1,377,809 | 1,379,048 | 1,239 | - | - |
| ST12 | human | CM204254.1 | Insertion sequence | ST12_IS_90 | 1,379,085 | 1,380,575 | 1,490 | - | - |
| ST12 | human | CM204254.1 | Insertion sequence | ST12_IS_91 | 1,389,594 | 1,390,732 | 1,138 | - | - |
| ST12 | human | CM204254.1 | Insertion sequence | ST12_IS_92 | 1,447,542 | 1,448,401 | 859 | - | - |
| ST12 | human | CM204254.1 | Insertion sequence | ST12_IS_93 | 1,533,706 | 1,535,167 | 1,461 | - | - |
| ST12 | human | CM204254.1 | Insertion sequence | ST12_IS_94 | 1,553,381 | 1,554,814 | 1,433 | - | - |
| ST12 | human | CM204254.1 | Insertion sequence | ST12_IS_95 | 1,573,548 | 1,575,081 | 1,533 | - | - |
| ST12 | human | CM204254.1 | Insertion sequence | ST12_IS_96 | 1,612,708 | 1,614,257 | 1,549 | - | - |
| ST12 | human | CM204254.1 | Insertion sequence | ST12_IS_97 | 1,618,526 | 1,619,959 | 1,433 | - | - |
| ST12 | human | CM204254.1 | Insertion sequence | ST12_IS_98 | 1,660,011 | 1,661,544 | 1,533 | - | - |
| ST12 | human | CM204254.1 | Insertion sequence | ST12_IS_99 | 1,847,131 | 1,847,990 | 859 | - | - |
| ST12 | human | CM204254.1 | Genomic island | ST12_genomic_island_16 | 1,924,138 | 1,962,041 | 37,903 | - | ST12_IS_100, ST12_prophage_8 |
| ST12 | human | CM204254.1 | Prophage | ST12_prophage_8 | 1,929,934 | 1,968,748 | 38,814 | - | - |
| ST12 | human | CM204254.1 | Insertion sequence | ST12_IS_100 | 1,954,196 | 1,956,027 | 1,831 | - | - |
| ST12 | human | CM204254.1 | Genomic island | ST12_genomic_island_17 | 2,057,011 | 2,070,099 | 13,088 | - | - |
| ST12 | human | CM204254.1 | Insertion sequence | ST12_IS_101 | 2,069,694 | 2,070,553 | 859 | - | - |
| ST12 | human | CM204254.1 | Prophage | ST12_prophage_9 | 2,215,524 | 2,227,299 | 11,775 | - | - |
| ST24 | human | CM204252.1 | Insertion sequence | ST24_IS_63 | 31 | 1,274 | 1,243 | - | - |
| ST24 | human | CM204252.1 | Insertion sequence | ST24_IS_64 | 230,048 | 231,317 | 1,269 | - | - |
| ST24 | human | CM204252.1 | Genomic island | ST24_genomic_island_7 | 234,446 | 263,389 | 28,943 | - | - |
| ST24 | human | CM204252.1 | Prophage | ST24_prophage_5 | 580,452 | 633,427 | 52,975 | - | - |
| ST24 | human | CM204252.1 | Genomic island | ST24_genomic_island_8 | 581,093 | 636,570 | 55,477 | - | ST24_IS_65, ST24_prophage_5 |
| ST24 | human | CM204252.1 | Insertion sequence | ST24_IS_65 | 635,470 | 636,199 | 729 | - | - |
| ST24 | human | CM204252.1 | Insertion sequence | ST24_IS_66 | 954,135 | 955,454 | 1,319 | - | - |
| ST24 | human | CM204252.1 | ICE / IME | ST24_ICE/IME_105 | 963,678 | 965,594 | 1,916 | tet(M) | - |
| ST24 | human | CM204252.1 | Prophage | ST24_prophage_6 | 1,107,210 | 1,151,668 | 44,458 | - | - |
| ST24 | human | CM204252.1 | Insertion sequence | ST24_IS_67 | 1,150,766 | 1,151,870 | 1,104 | - | - |
| ST24 | human | CM204252.1 | Insertion sequence | ST24_IS_68 | 1,179,559 | 1,180,418 | 859 | - | - |
| ST24 | human | CM204252.1 | Insertion sequence | ST24_IS_69 | 1,287,385 | 1,288,648 | 1,263 | - | - |
| ST24 | human | CM204252.1 | Insertion sequence | ST24_IS_70 | 1,288,730 | 1,290,197 | 1,467 | - | - |
| ST24 | human | CM204252.1 | Insertion sequence | ST24_IS_71 | 1,299,193 | 1,300,331 | 1,138 | - | - |
| ST24 | human | CM204252.1 | Genomic island | ST24_genomic_island_9 | 1,302,707 | 1,314,500 | 11,793 | - | - |
| ST24 | human | CM204252.1 | Insertion sequence | ST24_IS_72 | 1,356,382 | 1,357,241 | 859 | - | - |
| ST24 | human | CM204252.1 | Genomic island | ST24_genomic_island_10 | 1,439,070 | 1,445,437 | 6,367 | - | ST24_IS_73 |
| ST24 | human | CM204252.1 | Insertion sequence | ST24_IS_73 | 1,444,617 | 1,445,475 | 858 | - | - |
| ST24 | human | CM204252.1 | Insertion sequence | ST24_IS_74 | 1,829,031 | 1,829,900 | 869 | - | - |
| ST24 | human | CM204252.1 | Genomic island | ST24_genomic_island_11 | 1,947,204 | 1,975,428 | 28,224 | - | ST24_IS_75 |
| ST24 | human | CM204252.1 | Insertion sequence | ST24_IS_75 | 1,963,316 | 1,964,720 | 1,404 | - | - |
| ST24 | human | CM204252.1 | Genomic island | ST24_genomic_island_12 | 2,056,913 | 2,066,927 | 10,014 | - | - |
| ST103 | buffalo | CM204253.1 | Insertion sequence | ST103_IS_59 | 31 | 1,274 | 1,243 | - | - |
| ST103 | buffalo | CM204253.1 | Insertion sequence | ST103_IS_60 | 606,715 | 607,444 | 729 | - | - |
| ST103 | buffalo | CM204253.1 | Insertion sequence | ST103_IS_61 | 621,737 | 622,960 | 1,223 | - | - |
| ST103 | buffalo | CM204253.1 | Prophage | ST103_prophage_3 | 1,102,211 | 1,146,762 | 44,551 | - | - |
| ST103 | buffalo | CM204253.1 | Insertion sequence | ST103_IS_62 | 1,147,385 | 1,149,000 | 1,615 | - | - |
| ST103 | buffalo | CM204253.1 | Prophage | ST103_prophage_4 | 1,198,112 | 1,251,963 | 53,851 | tet(M) | - |
| ST103 | buffalo | CM204253.1 | ICE / IME | ST103_ICE/IME_102 | 1,223,285 | 1,225,201 | 1,916 | tet(M) | - |

Methylation was adenine-dominated. 5-methylcytosine was effectively absent, at zero to four confidently methylated sites per genome, and 4-methylcytosine was low throughout, at 61 to 219 sites. Variation between isolates was restricted to 6-methyladenine and was pronounced. The human isolate ST24 carried 10,765 confidently methylated positions, of which 1,813 were methylated in at least 90% of reads. The buffalo isolate ST103 carried 1,155 confidently methylated positions, 314 of them methylated in at least 90% of reads. The two fish isolates and the second human isolate carried 64, 77 and 70 positions, which is not distinguishable from the calling background. In the two methylating genomes, methylated sites were distributed across the entire chromosome at a high per-site level, with a median methylation fraction of 0.78 in ST24 and 0.77 in ST103.

Where 6-methyladenine was sufficiently abundant for motif resolution, methylation in ST24 was concentrated at two target sequences. GGATC was methylated at 1,503 of 1,569 genomic occurrences (95.8%), at a mean of 77% of reads per site, with the modified adenine at position three. GCAAATK was methylated at 879 of 900 occurrences (97.7%), at a mean of 82% of reads, with the modified adenine at position five. A further 6,312 methylated positions in ST24 and 939 in ST103 did not resolve to a single consensus sequence. In the three low-methylation genomes, too few sites were methylated to define a motif.

### Restriction-modification content and specificity-subunit integrity

Three of the five carried an intact adenine methyltransferase yet deposited almost no 6-methyladenine. Annotation of the restriction-modification repertoire accounted for this observation in two parts.

The first concerns GGATC methylation in ST24. Only ST24 carried a Type II methyltransferase with predicted GATC specificity, a Dam-like enzyme matching the REBASE homolog M.Sagmin180ORF9570P at 100% identity, together with its cognate GATC restriction endonuclease. Since GGATC contains the GATC target, this lineage-restricted enzyme accounts directly for the more abundant of the two motifs. No other isolate carried a GATC-specificity methyltransferase or showed GGATC methylation.

The second concerns Type I methylation and the three non-methylating genomes, and relates to the specificity subunit and not the methyltransferase. All five genomes, including the three with no detectable 6-methyladenine, encoded an intact Type I HsdM of 487 to 526 amino acids, so the absence of methylation cannot be attributed to loss of the methyltransferase. The difference lay in HsdS and HsdR. In ST283, ST7 and ST12 an intact HsdM was preceded by a 64 amino acid *hsdS* stub and no HsdR, with a single 196 amino acid HsdS 664 to 695 kb away. Neither copy can present a target-recognition domain pair, and no assembled operon remains. Full-length subunits in this species run to between 330 and 531 residues, most often above 500, so the 196 amino acid product is a one-domain remnant. A methyltransferase lacking both a functional targeting subunit and a restriction partner would not be expected to methylate at a defined motif, as was observed. ST24 carried a complete clustered operon comprising an HsdR, an HsdM and a tandem array of three HsdS cassettes at adjacent loci, of 523, 189 and 429 amino acids, separated by a tyrosine-type DNA invertase (*psrA*), together with a 196 amino acid orphan copy 767 kb away. ST103 carried a complete operon, an HsdR of 991 amino acids followed by a single full-length HsdS of 399 amino acids and an HsdM, together with one 196 amino acid orphan.

The two genomes carrying both a complete operon and a full-length specificity subunit were those in which functional Type I methylation was detected. The 196 amino acid remnant was present as an orphan in all five genomes, and only ST24 and ST103 also carried a complete operon. DefenseFinder, applied independently and using a different scoring rule, also identified a complete Type I system only in ST24 and ST103.

The wider repertoire was consistent with this interpretation. Restriction-modification gene counts rose from 5 in ST283 and 7 in ST7 to 9 in ST12, 12 in ST103 and 15 in ST24. All five shared a Type IIG methyltransferase predicted to deposit 6-methyladenine, alongside Type II methyltransferases mostly predicted to be cytosine-specific, several of them annotated as 5-methylcytosine enzymes despite an almost absent 5-methylcytosine signal.

### Structure of the truncated subunit

Structure prediction supported the annotation at the level of the subunit. The three truncated orphan subunits each folded with high confidence, at a predicted local-distance difference test of 0.9 to 1.0, as a single compact domain of 196 amino acids. For comparison, the full-length subunits modelled from the two methylation-active genomes measured 399, 429 and 523 residues.

Structural superposition placed the remnant on the N-terminal target-recognition domain of the full-length subunit, aligning to residues 5 to 204 at a TM-score of 0.80 normalised by the 196-residue remnant and a root-mean-square deviation of 2.6 Å. These results identify the remnant as a single retained N-terminal recognition domain, consistent with the annotation.

### Type I system states across 1,742 genomes

The same annotation was applied to the 1,742 host-labelled public genomes. A complete Type I system was uncommon, present in 20.8% of genomes overall, and the truncated orphan observed in the three non-methylating closed genomes was the predominant state of the locus. Completeness was strongly host-stratified, at 35.3% of livestock genomes, 20.8% of human genomes and 6.5% of fish genomes, so the fish-associated majority containing ST283 and ST7 was the most restriction-deficient of the three classes. Mean maximum HsdS length followed the same order at 283, 262 and 213 amino acids, the fish mean close to the truncated allele that 1,299 of these genomes carry, called at 197 residues by the population annotation pipeline and at 196 in the closed genomes. The stratification was lineage-driven. Within each host class, the complete system was concentrated in particular sequence types and absent from others, reaching 100% in livestock ST651, 89.4% across all 66 ST103 genomes and 78.1% in human ST23, while absent from human ST1 and fish ST283 and present in 0.8% of fish ST7. Where a lineage spanned hosts its modal state was the same in each. ST103 was complete in all 11 of its fish members and in 45 of 52 livestock members, which indicates that the apparent host differences follow from the lineage composition of each host and not from the host environment acting on a shared genome.

Specificity-subunit integrity determined completeness. In every host class, the fraction of genomes with a full-length HsdS matched the fraction with a complete operon to within one genome, at 6.6% against 6.5% in fish, and identical at 20.8% in human and 35.3% in livestock genomes. Truncation of the subunit was therefore the feature rendering the system non-functional, and the relationship demonstrated in five closed genomes held across the population.

The components were not independently distributed. An *hsdS* gene of any length was present in 99.3% of genomes, the methyltransferase in 72.2%, the restriction subunit in 36.2%, and a full-length specificity subunit in 20.9%, with the complete operon at 20.8%. Three of these steps are nested, since a full-length subunit almost always accompanied a complete operon and the methyltransferase almost always accompanied an *hsdS* gene of some length. The exception is the step from restriction subunit to methyltransferase, which 164 genomes break by carrying an HsdR with no detectable HsdM.

The five states were unevenly distributed. The most frequent state, in 45.5% of the species at 792 of 1,742 genomes, was a methyltransferase with no restriction subunit. A complete system was second most frequent, total loss third at 18.4%, and an operon with methyltransferase and restriction subunit but a truncated specificity subunit accounted for 5.9%. The remaining 9.4% are the 164 genomes carrying a restriction subunit with no detectable methyltransferase, which are excluded from the inference that follows.

Cassette retention showed two further features. A spare *hsdS* gene was retained in 99.3% of genomes, including those that had lost both the methyltransferase and the restriction subunit. All 364 genomes with a full-length HsdS carried at least one further *hsdS* copy, 60% of them four or more, so the operon and its cassette reservoir are retained together wherever the system survives.

Loss had occurred repeatedly. Sixteen of the twenty-five sequence types with ten or more genomes were fixed, with at least 90% of members sharing a single state, placing transitions on lineage-defining branches. Across the 123 resolved sequence types, the complete system occurred in 29, the solitary methyltransferase in 51 and total loss in 36, and both loss states occurred in all three host classes. ST7 was 94.7% solitary methyltransferase and ST1 was 99.1%, whereas ST260 in fish and ST88 in humans had lost the locus entirely. Three lineages were polymorphic, indicating that loss is ongoing, with ST17 at 4.7% complete against 67.2% carrying no component, ST67 at 64.3% complete against 35.7% carrying none, and ST12 at 60.9% solitary methyltransferase against 39.1% retaining both partners with a truncated subunit.

The Type II GATC enzyme showed a distinct distribution, present in 18.7% of human genomes against 3.0% of fish and 1.9% of livestock genomes, and 8.0% of the species overall. The GGATC methylation dominating the ST24 methylome is therefore attributable to an enzyme largely confined to human-associated populations, which accounts for its absence from the fish and buffalo genomes.

### Mobile elements and resistance carriage

The five closed genomes carried an unevenly distributed set of mobile elements, comprising 10 prophages, five integrative and conjugative or mobilisable regions, 18 composition-defined genomic islands and 92 insertion sequences, a union of 111 discrete elements once the 14 genomic islands at 50% or more containment within another class were set aside. No integron, plasmid contig or plasmid-associated relaxase was detected, so all accessory determinants were located on the single circular chromosome. Element load varied with lineage, not with genome size, which differed by 227 kb across the panel.

Insertion sequences were numerically dominant, with 92 copies from 11 families across an approximately nine-fold gradient, from 36 in ST7 and 26 in ST12 to 13 each in ST283 and ST24 and 4 in ST103. Family-level composition per genome is given in Table S1.

Prophage content crossed host boundaries. The 10 prophages ranged from 10.2 to 66.0 kb at completeness of 38.7 to 87.4%, and Mash clustering resolved six clusters, two spanning host origins (Fig. S1, Table S2).

Resistance determinants were confined to a small number of element backbones. The fish isolate ST283 and the buffalo isolate ST103 carried the same Tn916 element at 99.8% pairwise nucleotide identity, encoding a MOB_T-family relaxase, the Tn916 integrase and the ribosomal-protection determinant *tet*(M). The element was integrated at distinct chromosomal positions in the two genomes, which is consistent with independent integration of a transferred element and not with shared vertical inheritance. The human isolate ST24 carried a divergent Tn916-family member, also with *tet*(M), at a third chromosomal location. The human isolate ST12 carried a Tn5253-type composite in two modules, the first containing *ant*(6)-Ia, *aph*(3′)-IIIa, *erm*(B) and *cat*(pC194) and the second containing *tet*(O) with a further aminoglycoside pair, a second *erm*(B) and *aadE*. The fish isolate ST7 carried no resistance element, despite the largest insertion-sequence load in the panel.

Intersecting determinant with element coordinates separated the two classes. All 12 curated acquired-resistance determinants sat on a Tn916 or Tn5253-type element, none in the core chromosome, on a prophage or on a composition-defined island. Of 176 virulence determinants, 175 were core-chromosomal, the exception being a VFDB-matched hypothetical gene beside an insertion sequence in ST12, and the pilus adhesin islands PI-1 and PI-2a sat at their conserved chromosomal sites in all five genomes. No element carried both a resistance and a virulence determinant.

### Anti-phage defence content

The five carried 29 anti-phage defence systems, and defence load followed the same order as restriction-modification completeness. ST24 carried the largest number at nine systems, followed by ST103 with seven and ST12 with six, whereas the two fish isolates carried four and three. The repertoire included restriction-modification systems of Types I, II and IIG, CRISPR-Cas of subtypes I-C and II-A, several abortive-infection families, and the Hachiman, Lamassu, SNIPE and SoFIC systems, the last three only in the two methylation-active genomes. CRISPR arrays detected independently were sparse, with a single resolvable array in ST103 whose spacers matched no element in the panel.

Across the panel, defence-system count varied inversely with insertion-sequence count at a Pearson correlation of −0.60. With five genomes this is an observation and not a statistical test.

Extending the defence annotation to 257 host-labelled genomes, comprising 100 human, 100 livestock and 57 fish, reproduced the same order. The mean number of defence systems per genome was 3.3 in fish, 5.7 in livestock and 6.4 in human genomes. CRISPR-Cas was present in every genome in every host class, so the host difference was attributable entirely to the accessory systems. The fish repertoire was comparatively shallow, dominated by CRISPR-Cas, a Type IIG methyltransferase and the abortive-infection system AbiH. The independent DefenseFinder Type I call reproduced the rank order of the specificity-subunit analysis, at 1.8% in fish, 20.0% in human and 28.0% in livestock, corroborating the result using a second tool and a second scoring rule.

## DISCUSSION

The present study shows that *S. agalactiae* retains the components of a Type I restriction system that is non-functional in most of its lineages. Across 1,742 genomes the component frequencies form a graded distribution consistent with progressive loss from one end of the operon. In five closed genomes spanning fish, human and ruminant hosts, the two carrying a complete operon with a full-length subunit were the two in which methylation was detected, whereas the three retaining only a 64 amino acid stub and a distant 196 amino acid copy deposited no detectable 6-methyladenine despite an intact methyltransferase. A functional HsdS presents two target-recognition domains that together recognise a bipartite site (4), so a single-domain remnant cannot direct sequence-specific methylation, and the methylated positions that resolved to no consensus in the two active genomes are consistent with a bipartite target of low genomic frequency. These data indicate that the capacity of this species to methylate its own chromosome is determined by the integrity of the specificity subunit and not by the presence of the methyltransferase.

The distribution of states is informative about the direction of change in a way that component frequencies alone are not. If the complete operon were a recent acquisition spreading into lineages that had not previously carried one, there would be no reason for 45.5% of the species to carry a methyltransferase without a restriction subunit, since an acquired operon carries its three genes together. Loss is constrained in order, because a cell losing the methyltransferase first would expose an unmethylated chromosome to its own restriction endonuclease (6), whereas loss of the restriction subunit carries no comparable immediate cost. The predicted consequence, an accumulation of solitary methyltransferases, is the observed modal state. Type I systems can also be gained horizontally, with acquisition shown to increase pathogenicity through methylation-mediated regulation and, in *Aeromonas veronii*, to increase drug resistance (18, 19), so what the state distribution constrains is the direction of the dominant process within this species. Two further observations are consistent with this interpretation. Near-universal retention of a specificity-subunit gene in genomes that have lost both partners is the expected residue of a formerly complete system and not a precursor to one. No genome carried a full-length subunit without additional copies, so the operon is not found without its cassette reservoir.

Alves et al. (2) established the functional importance of restriction in this species, identifying a Type II system associated with the CC17 clade, demonstrating its barrier effect on genetic exchange by transformation, and showing that it regulates NanR expression and promotes murine colonisation. The present study addresses a different question at a different scale. Whereas their system is Type II, acquired, restricted to one clade and characterised functionally, the system described here is Type I, lost, absent from most lineages, and characterised across the species. The two results are complementary. The earlier work accounts for the genetic recalcitrance of one hypervirulent human clade, whereas the present results describe the extent and molecular basis of restriction deficiency in the remainder of the species. Base-resolution methylomes for four human clinical strains of this species have also been reported (17). The two human genomes here agree with that set in being adenine-dominated, and the fish and buffalo methylomes have no published counterpart.

The four best-characterised streptococcal species now occupy three distinct configurations of this system. *S. pneumoniae* and *S. suis* retain the operon together with a reservoir of specificity cassettes and recombine them (4, 5), whereas group A *Streptococcus* retains the operon without the spare alleles (16). The present results place *S. agalactiae* in the converse position, retaining the cassette almost universally while having lost the complete operon in about four genomes in five across the species. In ST24 the cassettes are separated by a tyrosine-type DNA invertase, so the recombinase required for switching is present in at least one lineage that retains a functional system. Switching of this kind is one of several phase-variable epigenetic mechanisms in host-associated bacteria (20, 21). The comparison suggests that the two halves of this system are subject to separable selection (22), since a lineage may retain the operon while discarding the spare cassettes, as in group A, or retain the cassettes while losing the operon, as in most of group B. The greater persistence of the cassette than of the operon across this genus is not explained by the present data.

The lineages least able to restrict incoming DNA were the fish-associated majority, as also reported for restriction-modification content in bovine-associated and human-associated *Staphylococcus aureus* (23). The two fish lineages in this panel carried the largest insertion-sequence loads together with resistance determinants on conjugative elements shared across host origins, in a production system where antimicrobial use is widespread (24). The Tn916 element shared by the fish and buffalo isolates was therefore independently acquired and not inherited from a common ancestor (25, 26). This association should be interpreted with caution. The restriction side of the relationship was measured across 1,742 genomes and the mobile-element side was not, so the link is supported at species scale on one axis only. A survey of more than 40,000 genomes reports the opposite association within species, with more restriction-modification systems accompanying more acquired resistance genes (27). That survey counts systems, whereas the present analysis scores functional integrity, and the two diverge here, a specificity-subunit gene being present in 99.3% of genomes and a full-length subunit in 20.9%. Scoring insertion sequences and integrative elements across the same population would address this. The clean separation of resistance from virulence determinants across these five chromosomes should not be generalised, since an integrative and conjugative element carrying both multidrug resistance and predicted virulence factors has been described in this species (28).

Two observations qualify this interpretation. The first concerns the mobility of the barrier itself. The Type II systems described in CC17 are encoded on mobile genetic elements (2), and a composite integrative and conjugative element recently described in this species incorporates a constituent element designated ICESan95_hsdM (29). Restriction-modification in this species is therefore itself transmissible by conjugation, and the distribution reported here will reflect chromosomal loss and element-borne acquisition acting together, in proportions that the present data do not resolve. The second concerns an inference drawn in the earlier literature. Of the three host classes, fish-associated populations carry a complete system least often and are, on published evidence, among the most clonal (10, 13, 30). A probable resolution is that clonality in farmed fish populations is imposed independently of the genome. Sequence type 283 has dispersed between continents with repeated bidirectional host switching between humans and fish (31), a pattern expected where a small number of clones are moved by trade and not where local diversification occurs. Permissiveness to incoming DNA and epidemiological isolation are therefore compatible.

Five limitations constrain these conclusions. The character was not polarised on a rooted phylogeny, so the inferred direction of change rests on parsimony together with the constraint that the methyltransferase cannot be lost first, and a rooted phylogeny including *S. dysgalactiae* would test this directly. Completeness and subunit integrity were determined by annotation, corroborated by two independent tools applying different scoring rules, and were not tested by gene knockout. The 164 genomes scoring a restriction subunit with no methyltransferase most probably carry a divergent or fragmented enzyme the pipeline missed, and were excluded from the directional inference. The near-absent cytosine signal despite several predicted cytosine-specific enzymes may reflect the lower sensitivity of nanopore 5-methylcytosine calling or target motifs of low genomic frequency (32). The population analysis used draft assemblies, which fragment at tandem repeats, so cassette counts and any population-scale element count are a lower bound. None of these limitations affects the central observation, that methylation was detected only in the closed genomes carrying both an intact operon and a full-length subunit, and that the population distribution matches the same mechanism.

In summary, most lineages of *S. agalactiae* retain the specificity cassettes of a Type I system while having lost the operon that uses them, and the lineages shared between farmed fish and human infection are those in which functional restriction is scarcest. Surveys that score Type I restriction content by the presence of *hsdS* will therefore record a barrier that most lineages of this species can no longer impose.

## MATERIALS AND METHODS

### Bacterial isolates

Five *Streptococcus agalactiae* isolates were examined, two from farmed tilapia (*Oreochromis* spp., ST283 and ST7), two from human clinical infection (ST12 and ST24), and one from water buffalo (*Bubalus bubalis*, ST103). Isolates are identified by sequence type, with strain designations and accessions in Table 1.

### Sequencing, basecalling and assembly

High-molecular-weight genomic DNA was sequenced on the Oxford Nanopore MinION platform using a native barcoding kit (SQK-NBD114.24) and an R10.4.1 flow cell (FLO-MIN114). Raw signal was basecalled with Dorado in super-accuracy mode using all-context models for 6-methyladenine, 5-methylcytosine and 4-methylcytosine, producing an unaligned modBAM carrying per-read MM and ML modification tags. Genomes were assembled with Flye (33) in nanopore high-quality mode, polished with Medaka, and reoriented to begin at *dnaA* using dnaapler. Reads were mapped back to each isolate’s own closed chromosome with modification tags preserved, and continuous genome-wide coverage taken as evidence of completeness.

### Methylation and motif calling

Per-site methylation was quantified with modkit, which produced strand-resolved bedMethyl tables for every modified position. Methylated motifs were identified with MicrobeMod (34; preprint), which calls methylated sites from the aligned modBAM, extracts the enriched motifs, and links each to the responsible methyltransferase and restriction-modification genes, applying a per-position statistical test at a coverage of at least ten reads. Methylation counts reported here are model-based calls and not the larger set obtained by applying a raw fraction threshold to the per-position table, which retains the low-context background characteristic of native 6-methyladenine calling (32). Motif calls were cross-checked against REBASE (35).

### Restriction-modification annotation and modelling

The restriction-modification repertoire of each genome was annotated using the MicrobeMod annotate_rm module, which predicts genes using profile hidden Markov models built from DefenseFinder (36), PFAM and REBASE, and assigns each a system type, role, predicted methylation type and closest REBASE homolog. Type I HsdM, HsdR and HsdS gene lengths and arrangement were extracted to assess completeness and subunit integrity. Subunit structures were predicted with ESMFold (37) and assessed by predicted local-distance difference test and domain length, and truncated-to-full-length superpositions were scored by TM-score and root-mean-square deviation.

### Mobile-element reconstruction and cargo mapping

Prophages were detected and annotated from the closed chromosomes, completeness estimated with CheckV (38) and relationships by Mash distance (39). Integrative and conjugative or mobilisable elements, composition-defined genomic islands, insertion sequences and integrons were identified on the same assemblies with geNomad (40), ICEberg (41), IslandViewer (42), ISEScan (43) and IntegronFinder (44), and MOB-suite (45) classified each molecule as chromosomal or plasmid. Acquired resistance determinants were called with AMRFinderPlus (46) and virulence determinants against VFDB (47), each assigned chromosomal coordinates. Conjugative element families were assigned against the described Tn916 and Tn5253 groups (25, 26, 48), and the pilus adhesin islands against their published loci (49). The carriage matrix was built by intersecting determinant with element coordinates, scoring each gene as element-borne or core-chromosomal, with the full gene content of every element examined and not only the interval around the determinant. Closure to a single contig fixed element boundaries, orientation and copy number, which draft assemblies cannot supply because they fragment at the insertion sequences flanking these elements.

### Anti-phage defence annotation

The anti-phage defence repertoire was annotated with DefenseFinder (36), one of the two standard catalogues of prokaryotic antiviral systems alongside PADLOC (50, 51), and CRISPR arrays were detected independently with MinCED (52). A single DefenseFinder run provided all defence-system counts reported in this study, for both the five closed genomes and the population subset described below.

### Population annotation and state classification

To establish whether the mechanism observed in five closed genomes is representative of the species, the restriction-modification repertoire was annotated across 1,742 quality-controlled public genomes carrying a host label (573 fish, 600 human, 569 livestock), reusing the host-labelled panel assembled for a companion study (H. A. Sule, M. A. F. Zulkiply, C. Y. Yu, N. M. S. Joseph, S. Omar, S. Amin-Nordin, I. S. Md Yasin, and M. N. A. Amal, unpublished data).

Assemblies were retrieved using the NCBI datasets tool, annotated with Bakta (53) and processed through the same annotate_rm pipeline. For each genome, the presence of an HsdM, an HsdR and a full-length HsdS was scored to classify the Type I system as complete, and the presence of a Type II GATC Dam-like methyltransferase was recorded. A subunit was called full length at 330 amino acids or more, the lower bound of the observed full-length range of 330 to 531 residues. The defence repertoire was annotated on a subset of 257 genomes (100 human, 100 livestock, 57 fish).

Each genome was assigned to one of five mutually exclusive states. COMPLETE carries a methyltransferase, a restriction subunit and a full-length specificity subunit, MR_noS the first two with a truncated subunit, M_only a methyltransferase with no restriction subunit, R_noM a restriction subunit with no methyltransferase, and NONE neither. The complete state so defined agreed exactly with the independently scored completeness flag, at 363 of 1,742 genomes.

Lineage-level fixation was assessed for every sequence type with at least ten genomes, a lineage being classified as fixed where at least 90% of members shared a single state. Sensitivity of the host ordering to the subunit length threshold was tested across cut-offs from 280 to 400 amino acids.

### Data availability

Complete genome sequences are available under BioProject PRJNA1513427 and assembly accessions GCA_062057445.1 to GCA_062057449.1. Every software version and parameter is recorded in the deposited notebooks, and the state classification and lineage analysis are reproduced by a single script. All analysis code, intermediate outputs and the full 1,742-genome feature table are archived in Zenodo (54). All quantitative values reported here were taken directly from archived tool outputs.

## SUPPLEMENTAL MATERIAL

Supplemental file 1 contains Fig. S1, prophage cluster membership and insertion-sequence family composition, with Table S1, insertion-sequence families per genome, and Table S2, the prophage inventory. Circular genome atlases, the inverted-repeat analysis, the 1,742-genome feature table, the methylation tables and all analysis code are in the Zenodo deposit.

## ACKNOWLEDGEMENTS

The long-read sequencing was performed in the Laboratory of Vaccine and Biomolecules, Institute of Bioscience, Universiti Putra Malaysia.

## FUNDING

This study was financially supported by the Higher Institution Centre of Excellence (HICoE Vot No: 5220001), Ministry of Higher Education, Malaysia.

## AUTHOR CONTRIBUTIONS

Hussein Aliu Sule: conceptualisation, methodology, investigation, resources, data curation, software, formal analysis, validation, visualisation, and writing of the original draft and its revision. Choo Yee Yu: methodology, investigation, resources, data curation, validation, and writing - revision. Syafinaz Amin-Nordin: conceptualisation, resources, supervision, validation, and writing - revision. Ina Salwany Md Yasin: conceptualisation, methodology, supervision, validation, and writing - revision. Mohammad Noor Azmai Amal: conceptualisation, methodology, resources, supervision, funding acquisition, project administration, validation, and writing - revision. All authors read and approved the final manuscript.

## ETHICS

No new sampling of humans or animals was undertaken for this study. All five isolates were obtained as archived cultures from an established repository, the Laboratory of Aquatic Animal Health and Therapeutics, Institute of Bioscience, Universiti Putra Malaysia, which holds the tilapia isolates. The human clinical isolates had been recovered during routine diagnostic activity at Hospital Sultan Abdul Aziz Shah and Hospital Tengku Ampuan Rahimah, and the buffalo isolate from a veterinary submission to the diagnostic service of the Faculty of Veterinary Medicine, Universiti Putra Malaysia.

## CONFLICTS OF INTEREST

The authors declare that there are no conflicts of interest.

## FIGURE LEGENDS

**FIG 1.**
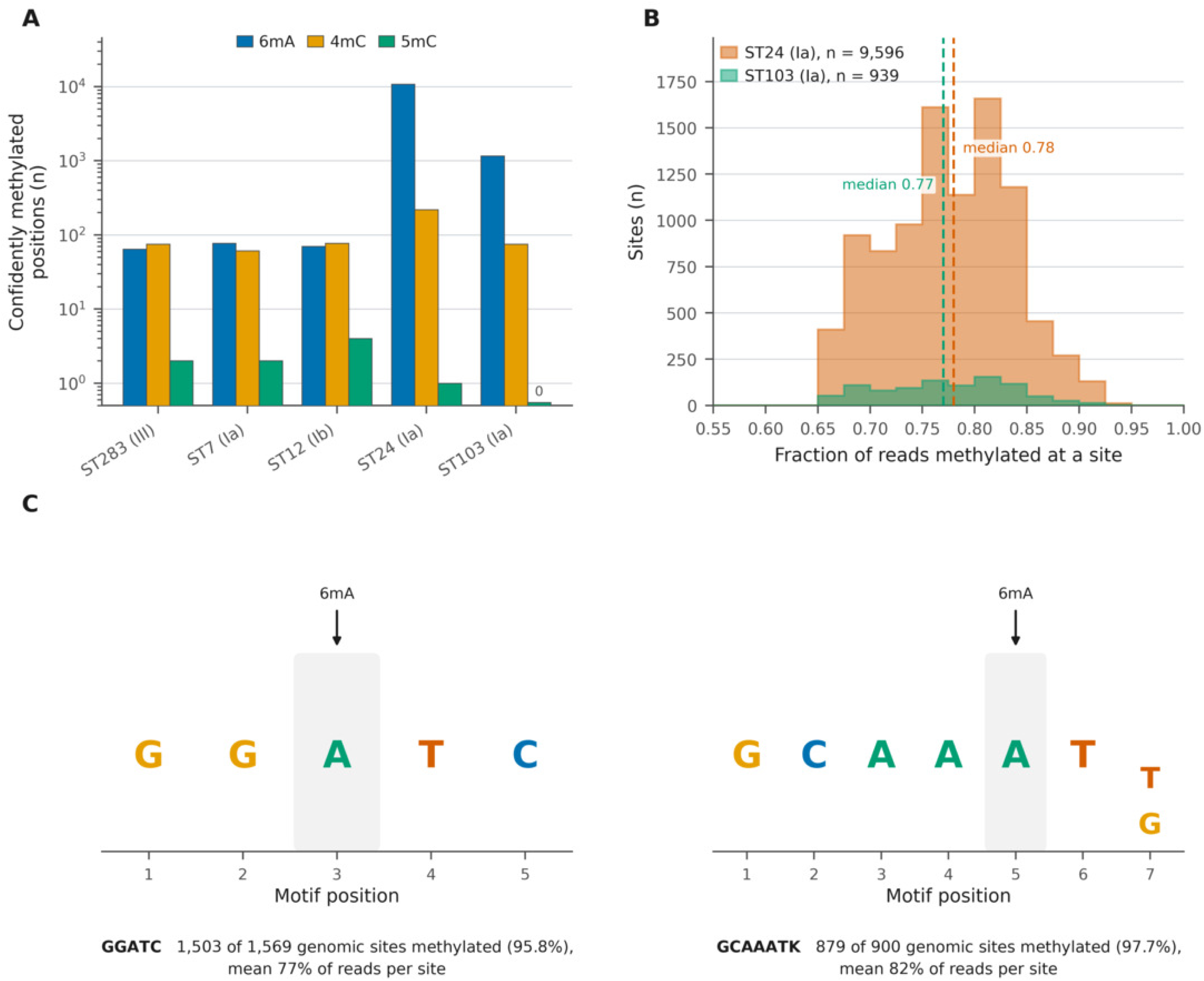
Methylation across the five closed chromosomes. (a) Counts of confidently methylated positions per genome for 6-methyladenine, 4-methylcytosine and 5-methylcytosine, on a logarithmic scale. (b) Distribution of per-site methylation fractions in the two methylating genomes, ST24 and ST103, with medians of 0.78 and 0.77. (c) Sequence logos and per-site methylation levels for the two motifs resolved in ST24, GGATC methylated at 95.8% of 1,569 genomic occurrences and GCAAATK at 97.7% of 900 occurrences, with the modified adenine indicated. Counts are MicrobeMod model-based calls at a minimum coverage of ten reads.

**FIG 2.**
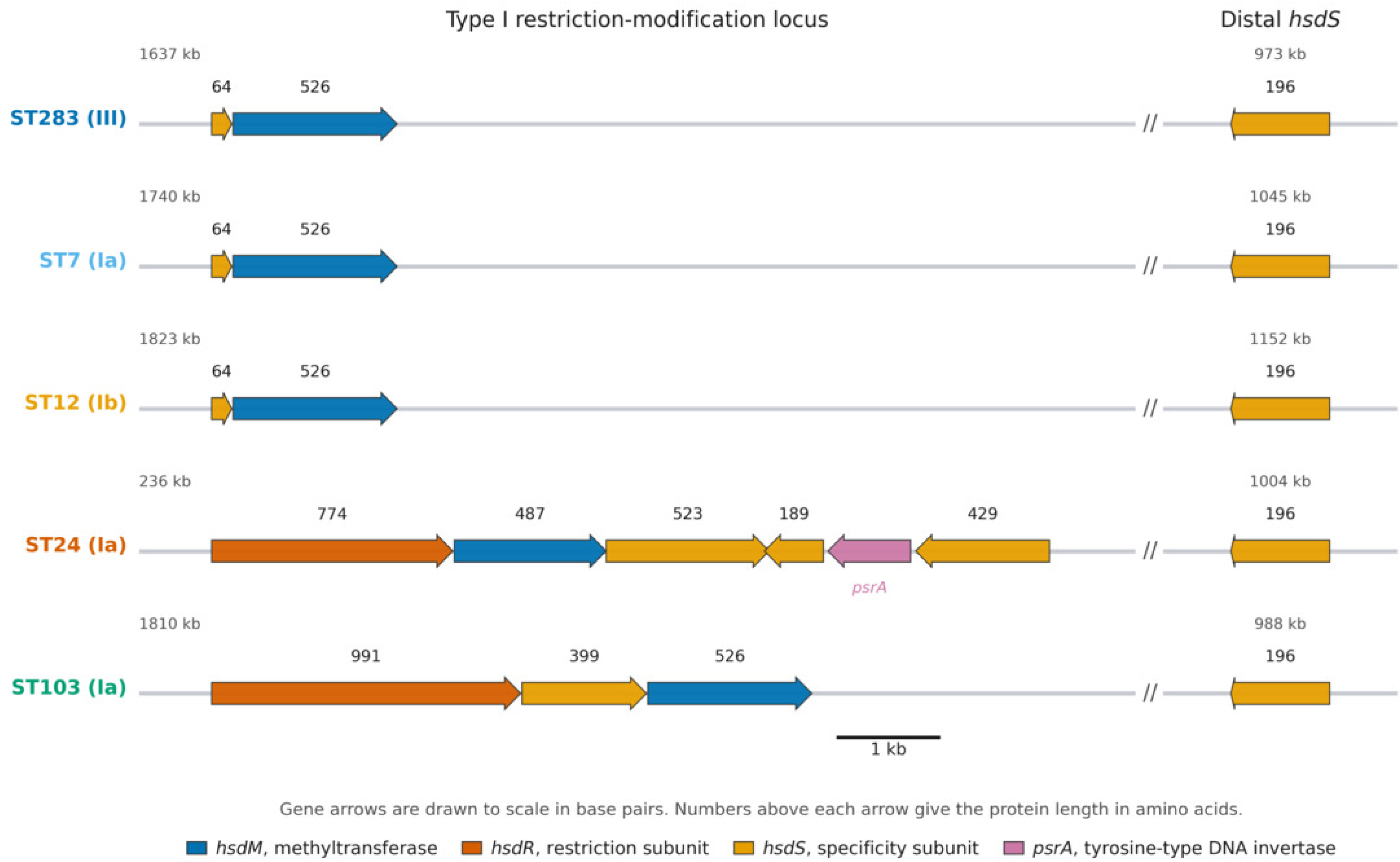
Type I restriction-modification locus architecture in all five genomes, drawn from the annotation of the deposited assemblies. Gene arrows are to scale in base pairs and the number above each arrow is the protein length in amino acids. Genes are coloured by role: methyltransferase (*hsdM*), restriction subunit (*hsdR*), specificity subunit (*hsdS*) and the tyrosine-type DNA invertase *psrA*. ST24 carries a clustered *hsdR*–*hsdM* operon followed by a tandem *hsdS* array of 523, 189 and 429 amino acid cassettes separated by *psrA*. ST103 carries a single *hsdR*–*hsdS*–*hsdM* operon with one full-length 399 amino acid subunit. ST283, ST7 and ST12 retain an intact *hsdM* preceded by a 64 amino acid *hsdS* stub, with no *hsdR*. Every genome also carries a 196 amino acid *hsdS* copy at a distant chromosomal position, shown in the right-hand panel with its coordinate. Full-length subunits run to 330 to 531 residues across the species.

**FIG 3.**
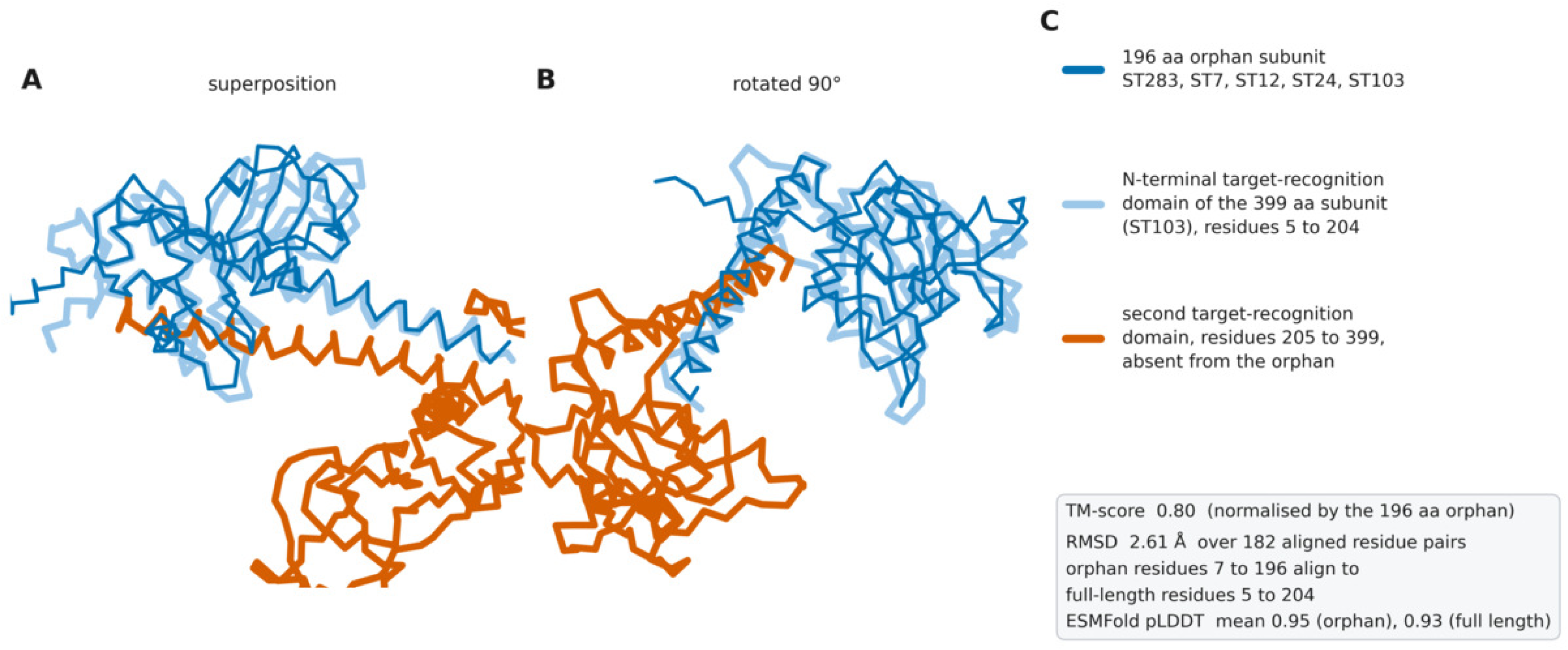
Structural superposition of the truncated specificity subunit on the full-length subunit. The 196 amino acid orphan, predicted with ESMFold at a mean predicted local-distance difference test of 0.95, is superposed by TM-align on the N-terminal target-recognition domain of the 399 amino acid full-length subunit of ST103. Orphan residues 7 to 196 align to full-length residues 5 to 204 over 182 residue pairs, at a TM-score of 0.80 normalised by the remnant and a root-mean-square deviation of 2.6 Å. The four modelled orphans give identical values, so one is shown. The second target-recognition domain, residues 205 to 399 and absent from the remnant, is coloured separately.

**FIG 4.**
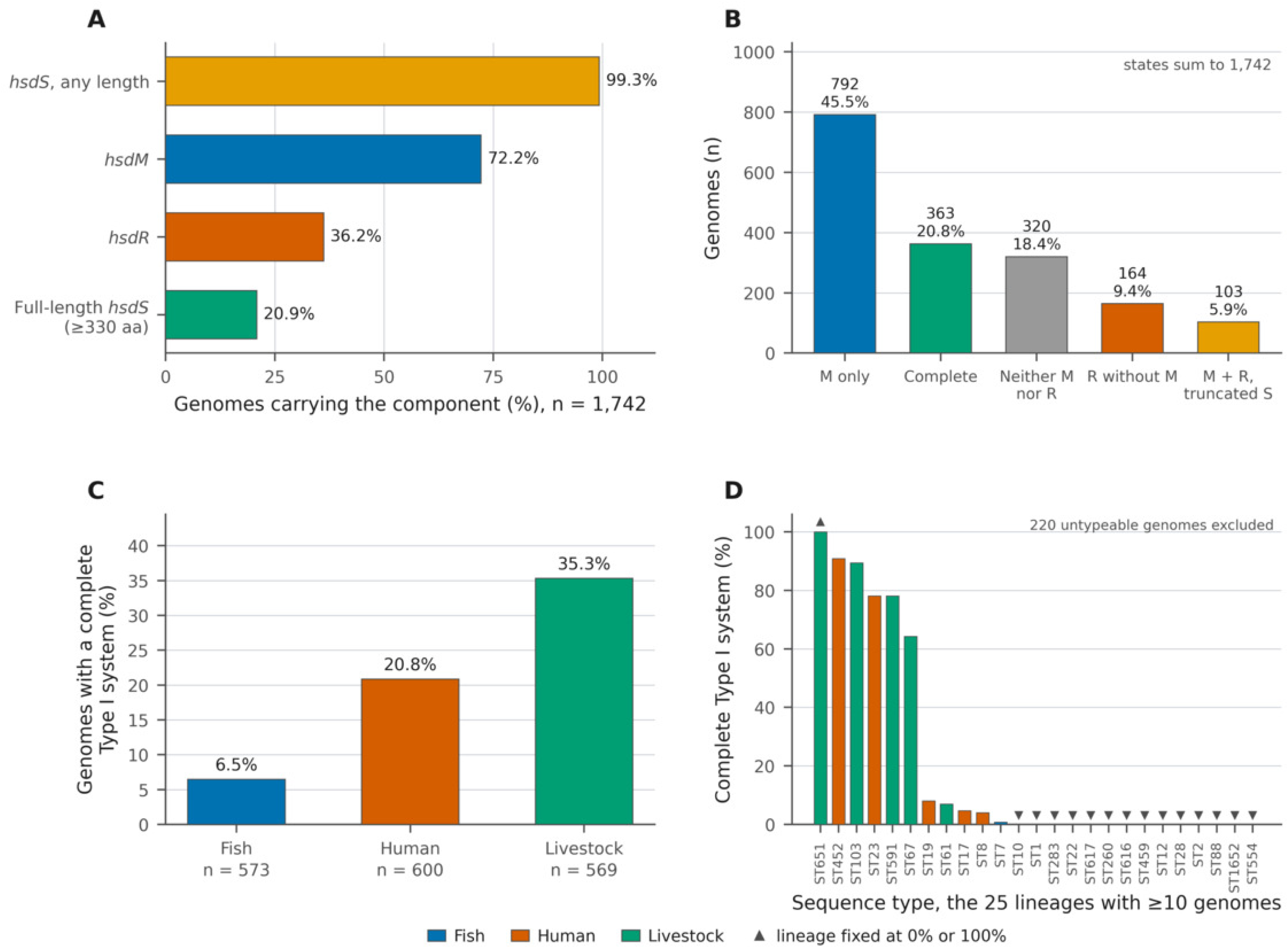
Distribution of Type I system states across 1,742 host-labelled genomes. (a) Component frequencies, with an *hsdS* gene of any length in 99.3% of genomes, the methyltransferase in 72.2%, the restriction subunit in 36.2% and a full-length specificity subunit in 20.9%. (b) Frequencies of the five mutually exclusive states, which sum to 1,742, with the methyltransferase-only state most frequent at 45.5% (792 genomes) and the restriction-subunit-without-methyltransferase state at 9.4% (164 genomes). (c) Proportion of genomes carrying a complete system by host class, at 6.5% in fish, 20.8% in human and 35.3% in livestock genomes. (d) The same proportion by sequence type for the 25 lineages with ten or more genomes, with fixed lineages marked. Host classes comprise 573 fish, 600 human and 569 livestock genomes.

**FIG 5.**
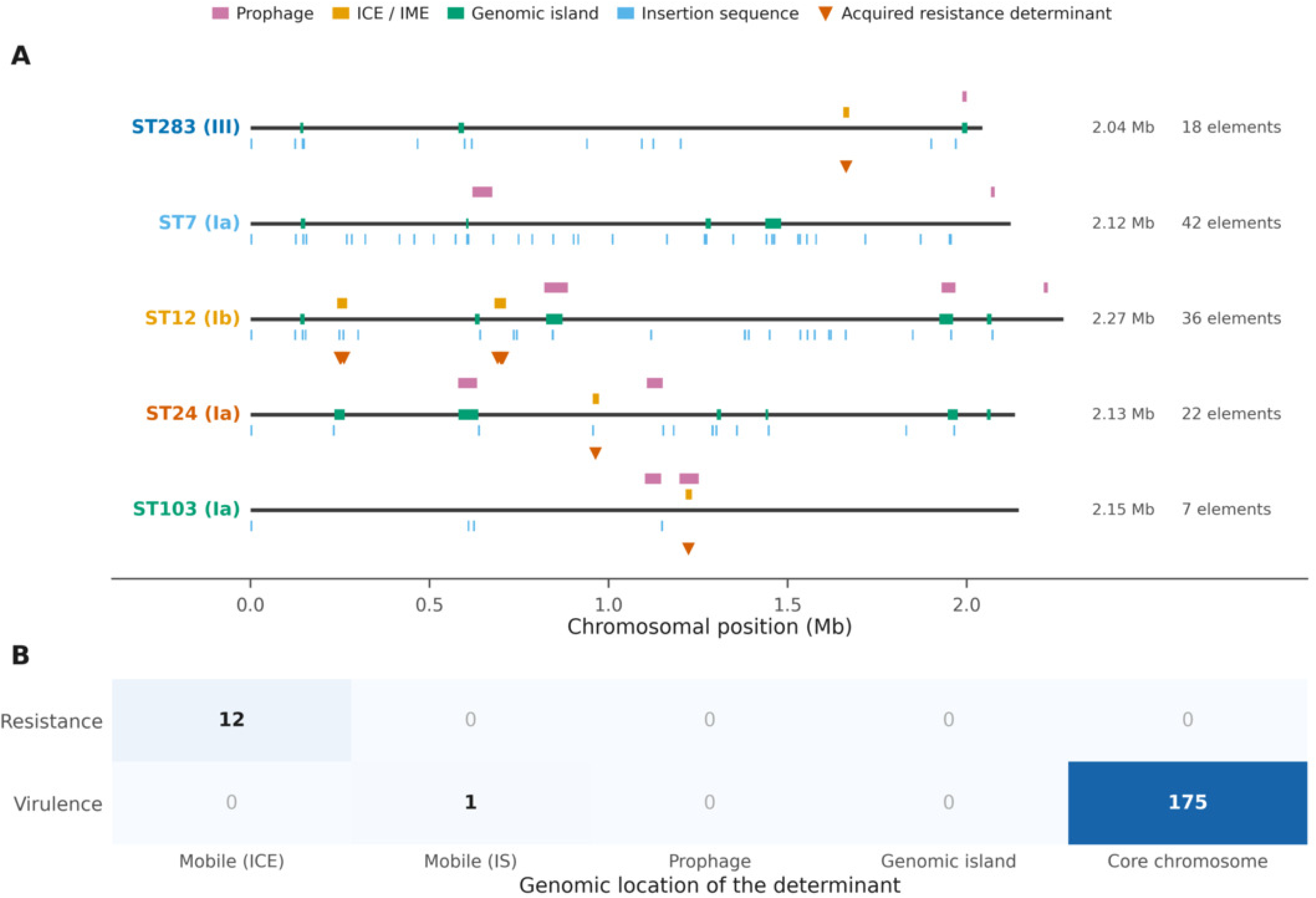
Mobile-element content of the five closed chromosomes with the determinant carriage overlay. Each chromosome is drawn to scale with prophages, integrative and conjugative or mobilisable regions, composition-defined genomic islands and insertion sequences marked on separate tracks. Acquired resistance determinants and virulence determinants are overlaid, showing all 12 resistance determinants on Tn916 or Tn5253-type elements and 175 of 176 virulence determinants in the core chromosome.

**FIG 6.**
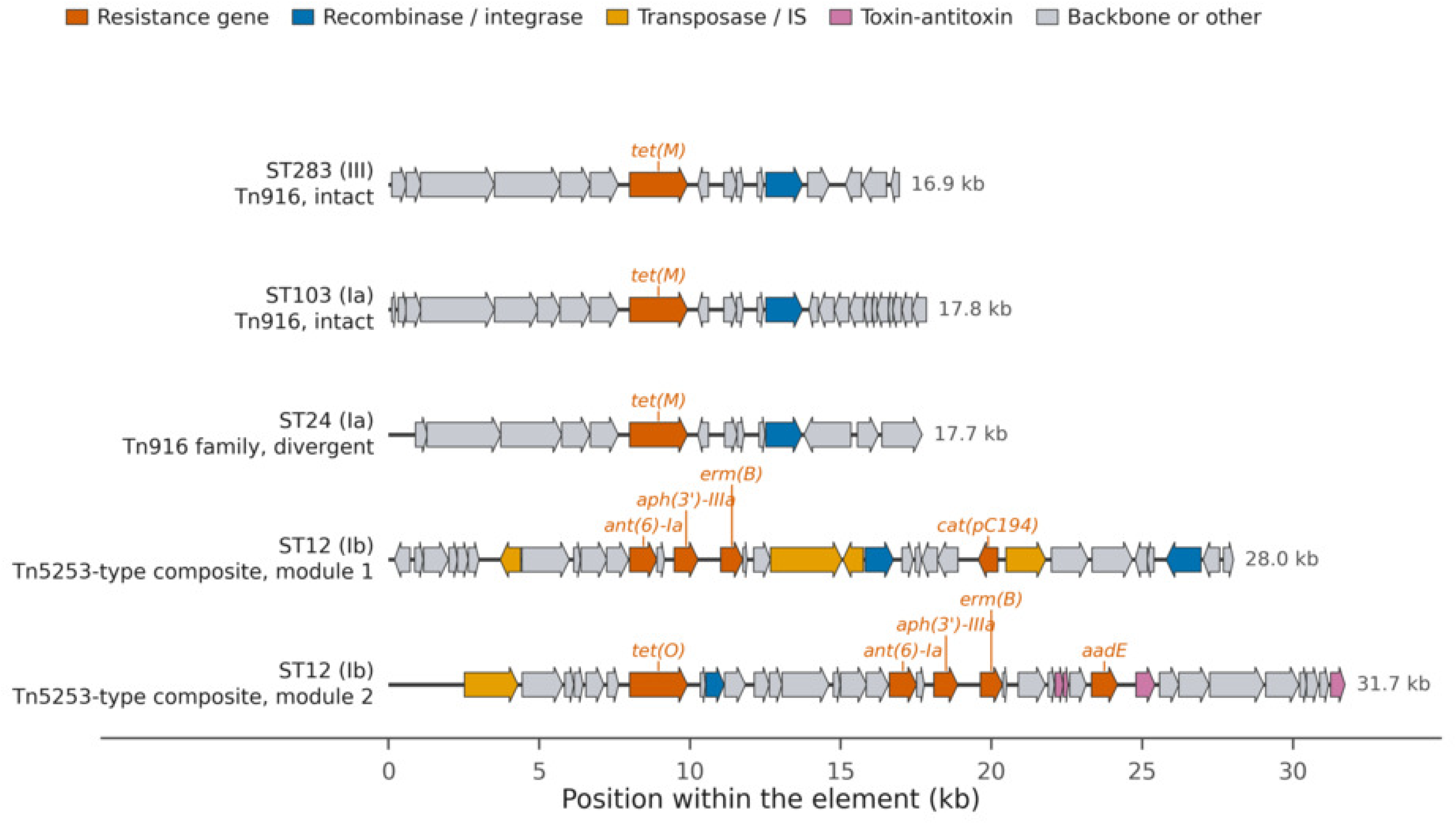
Structure of the resistance-carrying elements. The Tn916 element of the fish isolate ST283 and the buffalo isolate ST103, at 99.8% pairwise nucleotide identity and integrated at distinct chromosomal positions, is aligned against the divergent Tn916-family element of the human isolate ST24 and the two-module Tn5253-type composite of the human isolate ST12. Mobility genes, the integrase and each resistance determinant are labelled, with chromosomal insertion coordinates given for each element.

**FIG 7.**
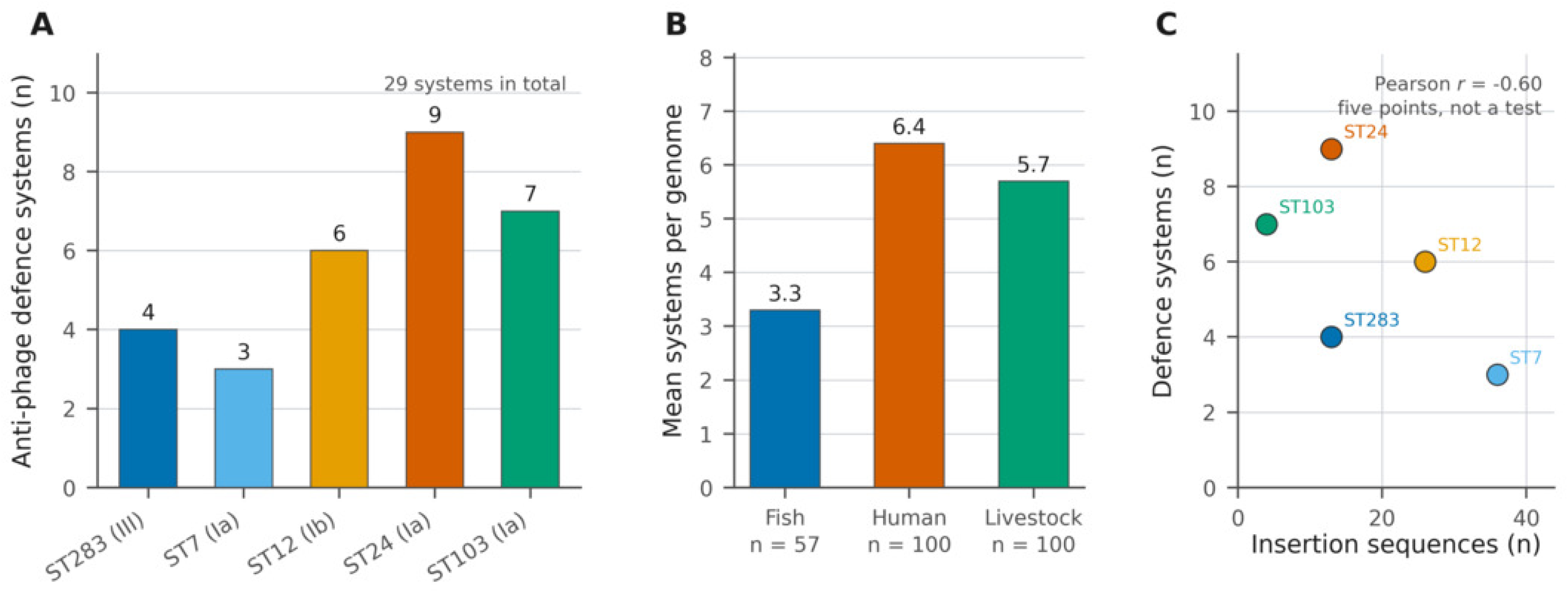
Anti-phage defence content. (a) Defence systems per genome across the five closed chromosomes by system family, totalling 29 systems. (b) Mean defence systems per genome in the 257-genome population subset, at 3.3 in fish, 5.7 in livestock and 6.4 in human genomes, with CRISPR-Cas present in every genome in every host class. (c) Inset, defence-system count against insertion-sequence count across the five closed genomes, Pearson correlation −0.60, shown as an observation on five points and not as a statistical test.

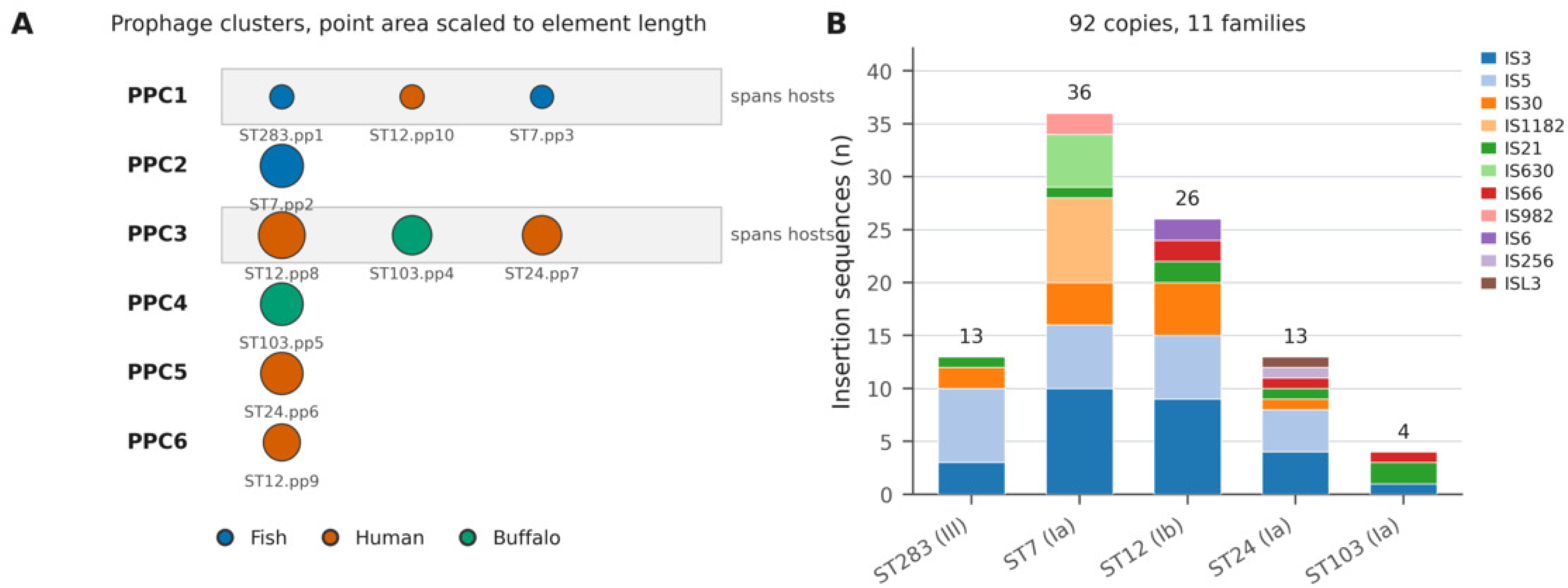

